# Characterization of Gut Macrophages in the Human Gut

**DOI:** 10.64898/2026.12.17.774496

**Authors:** Nathalie Stakenborg, Elodie Modave, Ceyhun Alar, Marcello Delfini, Marte Vandeput, Iris Appeltans, Elisabetta De Marco, Samuel Van Remoortel, Zheng Wang, Yara Meynen, David Wouters, Nika Pajk, Bo-Jun Ke, Gianluca Matteoli, Albert Wolthuis, Andre D’Hoore, Katy Vandereyken, Thierry Voet, Alejandro Sifrim, Guy Boeckxstaens

**Author notes:** These authors contributed equally (Nathalie Stakenborg, Elodie Modave, Ceyhun Alar, Marcello Delfini). These authors share senior authorship (Alejandro Sifrim, Guy Boeckxstaens).

## Abstract

In the murine gastrointestinal (GI) tract, macrophage (Mac) have different functions across the anatomical layers of the gut. For instance, Macs defend our body against pathogens whilst tolerating commensals in the lamina propria, they protect the gut-vascular barrier in the submucosa and they support enteric neuron function in the muscularis externa. Their heterogeneity is orchestrated by distinct microenvironmental niches across anatomical layers. Their dysregulation contributes to inflammatory bowel disease, colorectal cancer, and motility disorders. However, the diversity of human intestinal Macs and its relationship to the anatomical layers of the gut wall have mainly been characterized in gut biopsies consisting out of lamina propria. Here, we generated a high-resolution map of Mac populations across the human lamina propria, submucosa, and muscularis externa.

## Main

The advent of single-cell RNA sequencing (scRNAseq) technology has changed our traditional view on macrophages (Macs) beyond the idea that they are solely phagocytes responsible for the clearance of invading pathogens and apoptotic cells. Instead, Macs are increasingly recognized for their specialized tissue-supportive functions in their organ of residence^1, 2, 3^. Their exact function is reflected by a distinct transcriptomic signature shaped by their neighboring cells, a concept referred to as the Mac niche^4^.

In the gastro-intestinal (GI) tract, depending on the layer studied, Macs carry out different functions based on the microenvironmental needs. In the lamina propria gut layer, Macs continuously engulf and clear pathogens and dietary antigens that cross the epithelial barrier. This constant exposure to the luminal content installs a pro-inflammatory gene signature in lamina propria Macs^2, 5^. Within the submucosa, blood vessel-associated Macs protect the gut-vascular barrier, preventing the passage of bacteria into the bloodstream^6, 7^. In the deeper muscle layers of the murine gut, our group recently discovered a subpopulation of muscularis externa Macs residing in close approximation to the enteric nervous system (ENS). These Macs are located in close proximity to nerve fibers in the muscularis externa and to neurons of the submucous and myenteric plexus, located in the submucosa and between the two muscle layers of the intestine, respectively. These murine neuron-associated Macs (NA-Macs) are characterized by a transcriptome resembling that of murine microglia i.e. enriched with canonical microglia genes such as *Fcrls, Mef2a, Gas6, Hexb* and *Gpr34*^6^. They typically have a neuro-supportive phenotype that is maintained by ENS-derived transforming growth factor-β (TGF-β). These F11R+ NA-Macs are crucial for neuronal survival and function, as their depletion provokes neuronal loss and delays intestinal transit^1, 6^, a phenotype strongly resembling that of patients suffering from enteric neurodegeneration.

To date, our knowledge on Mac heterogeneity in the different layers of human intestine is rather limited and the human NA-Mac population still remains to be characterized. Previous studies have mainly focused on the lamina propria of small and large intestine revealing several subpopulations with either pro-inflammatory properties or with high antigen-presenting and phagocytic capacity similar to murine lamina propria Macs^8, 9, 10^. The submucosa and the muscularis externa, in which the NA-Macs reside, are however less well studied in humans. ScRNA-seq of the muscularis externa of the human large intestine revealed subpopulations of Macs expressing pathways involved in biological processes of neuronal health, but to what extent these represent the NA-Macs closely interacting with enteric neurons remains unclear^9^. In the present study, we have dissected the different layers of the large intestine, i.e. lamina propria, submucosa and muscularis externa, and used scRNA-seq to characterize the human gut Mac population in depth and to identify the human NA-Macs.

## Results

### In depth transcriptomic profiling of monocytes and Macs in the human colonic lamina propria, submucosa and muscularis externa

To characterize the human monocyte (Mono)/Mac heterogeneity in each intestinal layer, scRNA-seq was performed on sorted live CD45+ cells of non-diseased colon from 6 patients undergoing sigmoid resection due to carcinoma (Fig. 1a; Extended Data Fig. 1a). Of note, for the lamina propria we sorted 50% live CD45+ cells and 50% myeloid cells, since the percentage of myeloid cells was significantly lower in lamina propria compared to the muscularis externa and submucosa. We profiled the transcriptome of 102,660 cells following quality control and removal of contaminating cells. A similar number of cells was profiled for each intestinal layer (35,464 cells from lamina propria, 36,271 cells from submucosa and 30,925 cells from muscularis externa) (Extended Data Fig. 1b-c). Unsupervised clustering followed by annotation of the integrated gene expression data identified 12 clusters, including T cells (*CD3D, CD3E*), NK cells (*NCAM1, NKG7*), B cells (*CD19, BANK1*), plasma cells (*PTPRC, JCHAIN*), Mono (*VCAN, S100A8*), Mac1 and 2 (*CD14, CSF1R*), DCs (*FCER1A, CD1C*), neutrophils (*SELL, FCGR3B*), proliferating cells (*TOP2A, MKI67*), mast cells (*KIT, CPA3*) and ILC3 (*IL1R1, IL23R*) (Extended Data Fig. 1d; Source Data 1).

**Figure 1:**
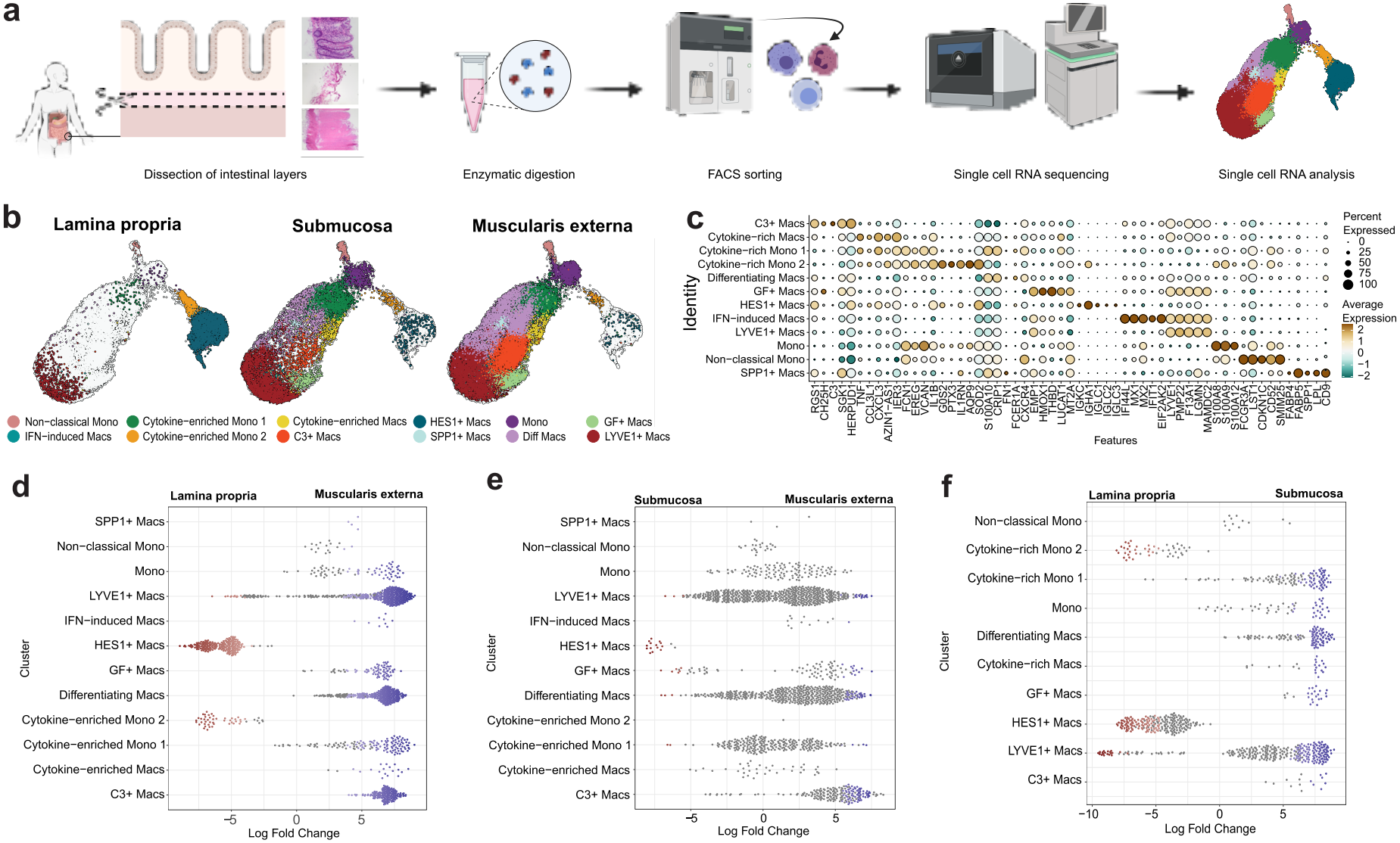
**a**, Graphical illustration of the dissection of different gut layers, enzymatic digestion, FACS sorting of CD45+ cells and single-cell RNA sequencing procedure. Created with BioRender.com. **b**, Uniform manifold approximation and projection (UMAP) dimensionality reduction and clustering analysis of droplet-based scRNAseq data obtained from the lamina propria, submucosal and muscularis externa layer of the gut (n = 30,605 cells in total) showing different subpopulations of monocytes (Monos) and macrophages (Macs), color coded on the plot. **c**, Dotplot with heatmap color coding to show expression for most differentially expressed genes of different Mono and Mac clusters in Fig. 1b. **d-f**, Beeswarm plot of the distribution of log fold change between lamina propria and muscularis externa (d); between lamina propria and submucosa (e) and between submucosa and muscularis externa (f). Differential abundance neighborhoods at FDR 10% are colored.

Since our main aim is to characterize the human NA-Mac population, we extracted the different Mono and Mac clusters from the original scRNA-seq dataset (Extended Data Fig. 1a) and re-clustered them to better define Mono and Mac subpopulations across the 3 different intestinal layers, including the NA-Mac cluster (Fig. 1a-b). After identification of the general subpopulations, including Monos (*LYZ, FCN1*), differentiating (Diff) Macs (*CCR2, LYZ, CD14*) and mature Macs (*CD68, CD14, CSF1R, FOLR2*)(Fig. 1c; Source Data 1), we compared the different Mono and Mac subpopulations across the three intestinal layers. Hereby, we identified 12 different Mono and Mac subpopulations (Fig. 1c; Source Data 1): non-classical Mono (*FCGR3A, CDKN1C, CD52*), classical Mono (*S100A12, S100A8, VCAN*), cytokine-enriched Mono 1 (*FCN1, TNF, EREG*) and 2 (*GOS2, PTX3, IL1RN*), Diff Macs (*S100A10, CRIP1, FN1*), cytokine-enriched Macs (*TNF, CCL3L1, CXCL3*), IFN-induced Macs (*IFI44L, MX1, IFIT1*), HES1+ Macs (*HES1, HSPA5, CXCL1*), SPP1+ Macs (*APOC1, CD9, FABP5*), LYVE1+ Macs (*LYVE1, PMP22, RNASE1*), growth factor (GF)+ Macs (*HBEGF, EMP1, THBD*) and C3+ Macs (*C3, RGS1, APOE*). Of interest, we noticed that the Mono and Mac heterogeneity in the lamina propria was highly different from the submucosal and muscularis externa layer, while there was a large overlap between the submucosal and muscularis externa Mono and Macs (Fig. 1d-f; Extended Data Fig. 2a-b).

For instance, in the lamina propria, HES1+ Macs and Cytokine-enriched Mono2 were highly enriched compared to submucosa and muscularis externa (Fig. 1d-f; Extended Data Fig. 2a-b). GO term enrichment showed that HES1+ Macs are involved in biological processes such as inflammatory response, cell chemotaxis and responses to oxidative stress and liposaccharides (Source Data 2; Fig. 2a). Regulatory network inference analysis using SCENIC^11^ showed distinct regulons characteristic for HES1+ Macs, including STAT4, PRDM and HES1, all involved in regulating immune responses (Fig. 2b; Source Data 3). In this respect, HES1+ Macs could be the human counterpart of murine Ly6C- MHCII+ Macs that maintain tissue homeostasis in the gut and defend the host against invading pathogens. Besides HES1+ Macs, the lamina propria is also enriched in cytokine-enriched Mono2, a monocytic cluster that is enriched in biological processes involved in bacterial defense, inflammatory response and innate immunity with regulon activation of NFκβ (*RELA*) signaling (Fig. 2a; Source Data 2). Trajectory analysis reconstructed the Mono-to-Mac differentiation to fit the direction of transcriptomic shifts (Fig. 2c). Selecting Mono as a root, we identified that HES1+ Macs are one terminal differentiation branch of lamina propria Macs. Along this trajectory path monocytic genes were downregulated, while mature Mac markers were increased (Fig. 1c; Fig. 2c-d). These findings suggest that lamina propria Macs undergo different transcriptional cell states to become mature HES1+ Macs. Also in the murine gut, incoming Ly6C+ MHCII- Monos continuously differentiate into mature Ly6C- MHCII+ Macs^12^.

**Figure 2:**
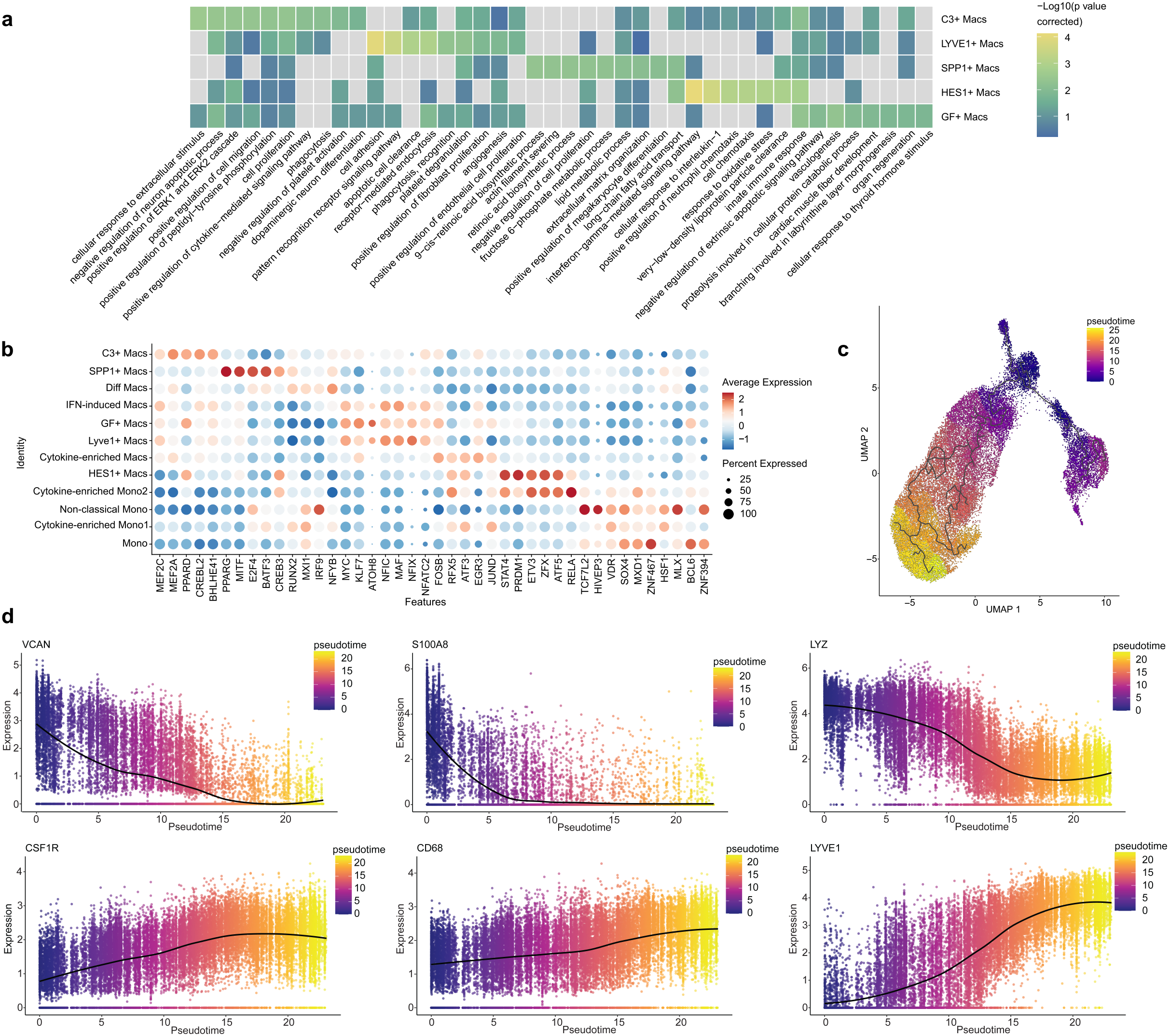
**a**, Heatmap showing the statistical significance (-log_10_) gene ontology (GO) terms (biological processes) associated with the top50 differentially expressed genes in different Mac subpopulations identified in Fig. 1b. **b**, Dot plot of transcription factor activity upregulated in different Mono and Mac subpopulations identified in Fig. 1b. Each dot represents the AUC value of a particular transcription factor in a specific cluster, with the size and color of the dots indicating the level of activity. **c**, Monocle trajectory analysis showing direction of transcriptional shifts between Mac subpopulations. **d**, Expression for selected gene expression through pseudotime. Cell colors represent psuedotime.

More distal from the gut lumen, there is a high overlap between Mono and Mac subpopulations from the submucosa and muscularis externa in contrast to the lamina propria (Fig. 1e-f). Indeed, by checking cellular abundance using MILO^13^ we found that HES1+ Macs were enriched in the lamina propria, while LYVE1+, C3,+ GF+ and Diff Macs were more abundant in the muscularis externa (Fig. 1e). On the other hand, there were no apparent differences in cellular abundance of these latter Mac subpopulations between the submucosa and muscularis externa, except for C3+ Macs (Fig. 1f; Extended Data Figure 2a-b).

GO term enrichment analysis of differentially expressed genes in these Mac subsets revealed that LYVE1+ Macs upregulate biological processes such as phagocytosis and endocytosis (*CD163, MRC1, GAS6, DAB2, CD36*), but also positively regulate endothelial proliferation (Fig. 2a; Source Data 2). In line, the gene signature of LYVE1+ Macs bears resemblance to the previously described gut blood vessel-associated Macs in mice^6, 14^. Dick and colleagues also reported that the transcriptomic signature of blood vessel-associated Macs is conserved in mice and humans across organs and referred to these immune cells as TLF+ (Timd4+Lyve1+Folr2+) Macs^15^. Regulatory network inference analysis showed distinct regulons characteristic for LYVE1+ Macs, including *MAF, MAFB, ETV5, HOXB5, HOXB7, FOXO3* and *NR1H3* (Fig. 2b). *Maf* was previously found to be a transcription factor that is crucial for perivascular Mac survival and function^16^ (Source Data 3). Pseudotime trajectory analysis showed that LYVE1+ Macs represent a second terminally differentiated branch (Fig. 2c). The observation that LYVE1+ Macs are not exclusively present in a particular gut layer can be explained by the fact that blood vessels are found in each gut compartment. GF+ Macs are a subset of LYVE1+ Macs which have an increased expression of growth factors (*HBEGF, VEGFA*) and chemoattractant factors (*CCL2, CCL18, IL6*). GO term enrichment showed that this Mac subset is not only involved in angiogenesis, but also in neuronal and smooth muscle cell survival (Fig. 2a; Source Data 2). Similar to LYVE1+ Macs, GF+ Macs express regulons involved in terminal Mac maturation (*MAF, MAFB*), but also show increased transcription factor activity for Mac activation (*ELK1, KLF7, STAT3*) and growth factor production (*NFIC*) (Fig. 2b; Source Data 3). GF+ Macs were found to be a third terminally differentiated branch using pseudotime trajectory analysis (Fig. 2c).

Another main Mac population present in the submucosa and muscularis externa are the C3+ Macs, which are characterized by the enrichment of biological processes associated with neuronal survival and differentiation (Fig. 2a; Source Data 2). Notably, this Mac subpopulation resembles the previously described gene signature of the HLA^hi^ Mac subset in the human heart, lung and kidney that is claimed to be nerve-associated^15^. SCENIC analysis showed that this C3+ Macs showed increased transcription factor activity for *MEF2A* and *BHLHE41*, transcription factors involved in tissue-regulatory functions and linked to self-renewal, respectively (Fig. 2b; Source Data 3). Pseudotime trajectory analysis revealed that C3+ Macs are a fourth terminally differentiated branch (Fig. 2c). The nearly exclusive presence of this Mac subset in the submucosa and muscularis externa can be attributed to the presence of the submucosal and myenteric plexus of the ENS in these respective gut layers. Taken together, we here show that depending on their anatomical location, there is a specific enrichment of different Mac subpopulations with HES1+ Macs as representative for the lamina propria layer, while GF+, LYVE1+ Macs and C3+ Macs are preferentially located in the submucosa and muscularis externa.

## Discussion

In the murine GI tract tissue resident Macs carry out different functions depending on their microenvironment. Here, we described that also in the human gut distinct Macs are located in specific sub-anatomical niches. HES1+ Macs are predominantly found in the top of the lamina propria, while LYVE1+ Macs are enriched within the submucosal layer and C3+ Macs are enriched in the submucosa and muscularis externa.

The function and phenotype of Macs is controlled by so-called tissular “niches” that imprint their niche-specific identity^4^. This is of particular interest to complex organs such as the GI tract, in which specific microanatomical locations are responsible for the different GI functions. In the lamina propria layer of the gut, Macs are tasked with supporting oral tolerance towards food and commensal antigens, whilst also eliminating pathogens that breach the epithelial barrier^2^. We here observe, similar to others, that HES1+ Macs expressing *ADAMDEC1, ACP5* and *IL4I1*^9, 17, 18^ are a predominant Mac population in the lamina propria. This Mac population primarily locates at the top of the colonic lamina propria, thus populating a niche with a high epithelial turnover where they phagocytose apoptotic cells and protect the host against invading pathogens^18, 19^. The Notch-target gene *HES1* is a transcription factor important for epithelial homeostasis^20^ and immune suppression^21^, suggesting Notch signaling is involved in reprogramming this lamina propria Mac subset. Besides HES1+ Macs, cytokine-enriched Mono2 were mostly present in the lamina propria. As the intestine is continuously exposed to luminal stimuli and apoptotic epithelial cells, there is a high turnover of lamina propria Macs via replenishment by circulating Ly6C+ MHCII- Monos which differentiate into mature Ly6C- MHCII+ Macs in mice^12^. These lamina propria Monos and Macs are well-known to possess a more pro-inflammatory transcriptional profile than their muscularis externa counterpart, a finding that is in line with the gene signature of the Cytokine-enriched Mono2 and HES1+ Macs^12, 22^.

The submucosal layer of the intestine, on the other hand, is a microanatomical region rich in blood and lymphatic vessels. In the murine GI tract, Lyve1+ Macs were found to be perivascular Macs that protect the gut-vascular barrier by preventing the dissemination of invading pathogens to the circulation^1, 23, 24^. In the human gut, we show that LYVE1+ Macs are located in each gut layer. Accordingly, these LYVE1+ Macs could also act as guardians of the gut-vascular barrier similar to the murine gut^8^. In mice and humans, the transcriptomic signature of LYVE1+ Macs is also highly conserved across organs and is referred to as TLF+ Macs^15^. Similar to Domanska and colleagues, the human LYVE1+ Macs had an increased transcription factor activity for *MAF* and *MAFB*, which are known for their role in promoting terminal Mac differentiation and self-renewal^9, 16, 25^. To date, it however remains to be identified which mediators induce the LYVE1+ Mac gene signature.

More distal from the gut lumen, a subpopulation of murine Macs is closely interacting with enteric neurons. This population plays a key role in the maintenance, support and defense of the ENS^5, 6, 26, 27^. These so-called NA-Macs possess a tissue-protective phenotype^5^, they are long-lived and express canonical microglia genes, such as *Hexb, Gpr34, P2ry12, Olfml3, and Fcrls* and transcription factors including *Mef2a* and *Bhlehe41*^6^. In the present study, we collected evidence that the C3+ Macs represent the human NA-Mac population in the gut. They also expressed canonical human microglia genes (*C3, P2RY12, TMEM119, HTRA1* and *OLFML3*) involved in immune surveillance, axon guidance and regulation of neuronal apoptosis resembling those observed in microglia^28, 29^. Accordingly, gene regulatory networks in C3+ Macs showed similarities with microglia such as activation of the *MEF2C* and *BHLHE41* regulons. Previous studies showed that microglial *MEF2C* expression was found to be crucial in preventing overactivation in neuroinflammatory disorders^30, 31, 32^, while BHLHE41 is recognized as a transcription factor involved in self-renewal in alveolar Macs^31^. Notably, in the CNS, loss of BHLHE 40 and 41 promotes a lipid-associated macrophage (LAM) phenotype in Alzheimer disease^33^, suggestive of a role in neurodegenerative disorders. To date, the spatial localization of these microglia-like NA-Macs in the human gut is lacking.

In conclusion, using scRNA-seq, we generated a high-resolution map of Mac populations across the human lamina propria, submucosa, and muscularis externa and found that distinct subpopulations were present in each gut layer.

## METHODS

### EXPERIMENTAL MODEL AND SUBJECT DETAILS

#### Human samples

Transmural sigmoid tissue specimens were obtained from patients undergoing a resection for colorectal cancer or idiopathic constipation (Extended Data Table 1). The resected colon was immediately inspected by an experienced pathologist following resection and macroscopically normal sigmoid tissue, >10 cm distal from the tumor, was placed in ice cold RPMI1640 medium and transported to the lab on ice. For scRNA-seq, 6 transmural sigmoid tissue specimens were collected (mean age patients: 71±13 years old; male/female ratio: 5/1; surgery indication: 6 cancer/0 constipation). None of the patients had autoimmune, infectious or inflammatory diseases or had received neoadjuvant chemotherapy or radiation therapy before the operation. Written informed consent was obtained from all patients. This study was approved by the UZ/KU Leuven Ethical Committee.

### METHODS DETAILS

#### Isolation of human Macs from colonic tissue

Resected colonic tissues were processed within 2 h after resection. Single-cell suspensions were obtained using a modified version of a previously published protocol^8^. In brief, the intestinal specimen was pinned into a Sylgard plate containing ice cold RPMI 1640 medium (Gibco). The muscularis externa was first removed with spring scissors, after which the mucosa was finely dissected from the submucosal layer. The mucosal layer was cut into strips and then incubated in sterile water containing 1x HBSS, 1 mM DTT, 1% penicillin/streptomycin (ThermoFisher), 0.5 mM EDTA (ThermoFisher) and 10 mM HEPES (ThermoFisher) two times for 20 min at 37°C to remove the epithelium shaking in a Hula Mixer. The remaining tissue was further minced and digested in RPMI medium containing 10% FCS, 1% penicillin/streptomycin (Gibco), 0.2 mg/ml Liberase TM (Roche) and 20 U/ml DNase I (Sigma-Aldrich) for 30 min while shaking in a Hula Mixer. The submucosal and muscularis externa layer were directly digested in RPMI 1640 medium containing 10% FCS, 1% penicillin/streptomycin (Lonza), 20 U/ml DNase I (Sigma-Aldrich) and 0.2 mg/ml Liberase TM or TH (Roche), respectively. The digested cell suspensions were passed through a 70-μm filter and washed. Next, lysis of red blood cell was performed for 2 min and the cells were washed again.

#### Flow cytometry and cell sorting

The single cell suspensions were stained in aliquots of 1 × 10*6 cells/100 μl PBS with 2% FCS (Gibco) and 0.78 mM EDTA for 30 min on ice. Nonspecific staining was blocked with FcR Blocking (BD Biosciences) before staining. Dead cells were excluded by 7AAD (BD Biosciences). Live CD45+ cells were obtained with a Sony MA900 sorter (KULeuven FACS Core Facility) for the submucosal and muscularis externa layer. To enrich for monocytes (Monos) and Macs in the mucosal layer 50% of the sorted cells were live CD45+ cells and the other 50% were live Monos and Macs (Extended Data Fig. 9). The following antibodies were used for staining: CD45 (clone HI30), CD3 (clone UCHT1), CD19 (clone HIB19), CD56 (clone HCD56), HLA-DR (clone L243) and CD14 (clone 63D3), all from BioLegend.

#### Single-cell library preparation

Cells were then resuspended in PBS with 0.04% BSA at 1000 cells/mL. Cell suspensions (target recovery of 6000-8000 cells) were loaded on a 10X Chromium Controller instrument to generate single-cell Gel Bead-in-Emulsions (GEMs). ScRNA-Seq libraries were prepared using GemCode Single-Cell 3′Gel Bead and Library Kit (10x Genomics, V3 technology) according to the manufacturer’s instructions. Sequencing was performed using Illumina NovaSeq 6000 at the KU Leuven Genomics Core Facility.

#### Preprocessing single-cell RNA-sequencing data

##### Quality control

Each cell was targeted to have at least 25,000 reads. Sequencing reads were aligned and annotated with the refdata-gex-GRCh38-2020-A (the human reference transcriptome provided by 10X Genomics) using the CellRanger count function (v6.1.2). To remove ambient RNA in each sample, SoupX (v1.5.0) was applied. Genes expressed in fewer than three cells were excluded from the newly generated count matrix^34^. After the generation of a Seurat object with the newly corrected (via SoupX) count matrix (v5.0.1) quality control was performed retaining cells expressing between 400 and 6,000 genes, 1,000 and 50,000 UMIs as well as less than 20% mitochondrial genes^35^. Standard downstream preprocessing was performed on all 18 samples separate, including data normalization with the LogNormalize function and data scaling with the identification of variable features, ensuring constant RNA content across cells. Dimensionality reduction was achieved through the Seurat RunPCA function, using 30 principal components to reduce the complexity of the dataset. Neighbors and clusters were then computed followed by a final UMAP reduction.

##### Dimensionality reduction, clustering and differential expression

The 18 preprocessed samples were merged in Seurat V5, followed by repeating the previous steps of data normalization, identification of variable features, scaling, and dimensionality reduction. This time, 35 principal components (PCs) were used to account for the greater amount of information present across 18 samples compared to a single sample separate. The resulting dataset was then integrated using the Harmony integration method^36^. Next, a final dimensional reduction method was performed using the RunUMAP function after neighbors and clusters were computed at a vector of resolutions ranging from 0.4 to 3. Doublets were removed using DoubletFinder (v2.0)^37^ as well as CD45- cells. The final annotation was manually curated by identifying the top marker genes through the Seurat V4 FindAllMarkers function using the Wilcoxon Rank Sum test. The Mono and Macs1 and Macs2 cell types were then subclustered and underwent the same processing steps until annotation.

#### Processing of scRNAseq data

##### Differential abundance testing

MiloR (v.2.0.0) was used to perform differential abundance analysis on the Monos and Macs comparing the different layers of the gut^13^. This package generates overlapping cell neighborhoods based on cellular states using a k-nearest neighbors graph, then computes neighborhood connectivity with calcNhoodDistance (d=35) after counting cells in each neighborhood with countCells. The differential abundance across the layers was evaluated with testNhoods and visualized with plotDAbeeswarm (alpha=0.25).

##### Pathway analysis

Innate DB was used to perform gene ontology (GO) term enrichment in order to identify biological processes linked to innate immunity^38^. The top50 most differentially expressed genes between the different Mono and Mac clusters were used as input.

##### Regulon activity expression

Gene regulatory network (GRN) analysis was performed with pySCENIC (v0.12.1) using default parameters and the processed Seurat object as input^11^. GRNBoost was used for GRN inference by identifying genes co-expressed with transcription factors (TFs), and RcisTarget was used to refine the network, keeping only target genes with the corresponding TF-binding motif. A regulon represents a TF and its target genes. The activity of each TF regulon was then calculated using AUCell, based on the area under the recovery curve (AUC). These AUC values were added to the Seurat data, scaled, and dimensionality reduction was performed before differential activation analysis using the FindAllMarkers on the regulon AUC matrix with the ROC test, applying no log2FC threshold and including only regulons present in at least 10% of cells.

##### Pseudotime trajectory construction

Using the R package Monocle3 (v1.3.1)^39^, the pseudotime trajectory of cells was inferred for all cells. The Seurat object was converted into a CellDataSet with the new_cell_data_set () function and the trajectory was taught, using the embeddings calculated within Seurat, using 520 centers by identifying the program of gene expression changes that the cells follow through the high-dimensional space defined by the expression of each gene. Then, it assigns a pseudotime value for each cell with the order_cells function using some cells from the “Mono” cluster as root.

## Data availability

The datasets generated during this study have been deposited in the European Genome-phenome Archive (EGA) public database under accession number XXX.

## Acknowledgements

We thank R. Chinnaraj and V. Dermesrobian from the KU Leuven FACS core, Y. Meynen from the LISCO institute and A. Verfaille from the KULeuven Genomics Core Facility for their excellent support. We also thank the Cell & Tissue Imaging Core (P. Vanden Berghe and T. Martens, KU Leuven) for confocal imaging (supported by AKUL 15/37 and FWO I001918N). The authors would also like to thank I. Terrasson and the lab technicians at the Pathology department of UZ Leuven for their excellent technical assistance. G. Boeckxstaens is funded by ERC Advanced grant no. 833816-NEUMACS. Z.Wang is supported by a PhD scholarship provided by the China Scholarship Council. S. van Remoortel is funded by a postdoctoral FWO grant (1289225N). G. Matteoli is supported by the European Union’s Horizon Europe Research & Innovation programme (FIBROTARGET, 101080523) and by the Fonds Wetenschappelijk Onderzoek (FWO) SBO S003525N, KU Leuven Internal Funds C14/24/129, ECCO Pioneer award 2023 and by a grant of the The Leona M. and Harry B. Helmsley Charitable Trust (FIBROFAT). T. Voet, A. Sifrim and K. Vandereyken (and Y. Meynen) are supported by a grant from The Leona M. and Harry B. Helmsley Charitable Trust to KU Leuven (1903-03785), Vlaamse Veerkracht (VV023-06 “PRISMO”) and the Leuven Future Fund (LFF). A. Sifrim is funded by FWO grant (G005923N) and KU Leuven (COLUMBO - IDN/21/006).

## Competing interests

G.M.: Research support from Boehringer Ingelheim and Ferring and speaking fees from Janssen and Boehringer Ingelheim.

## Author contributions

G.B., N.S, M.D. designed the study, wrote the original draft and designed the figures. G.B. and A.S. led the project and revised the manuscript. A.D’H. and A.W. carried out the surgeries. B.K. collected gut samples from the pathology department. N.S. prepared the single-cell suspension and M.D. sorted immune cells from the gut samples. Library preparation and sequencing were conducted by the Genomics Core Leuven. E.M. performed single-cell RNAseq analysis. Y.M., C.A., D.W., S.V.R., N.P., Z.W., M.V, E.D.M., K.V. and I.A. helped with the experiments. T.V. and G.M. provided intellectual input and provided reagents.

## Supplemental information

Figures S1–S3

Source Data 1. Differential expressed gene list of CD45+ cells; and monocytes and macrophages

Source Data 2. GO term enrichment of different macrophage subpopulations

Source Data 3. List of activated regulons per monocyte and macrophage populations

Extended Table 1. Patient metadata

## Figure legends

**Extended Data Figure 1: a**, Uniform manifold approximation and projection (UMAP) dimensionality reduction and clustering analysis of droplet-based scRNA-seq data obtained from the lamina propria, submucosal and muscularis externa layer of the gut (n = 102,660 cells) showing different CD45+ cell types, colour coded on the plot. **b**, UMAPs by intestinal layer, with colour coding representing clusters identified in the integrated dataset identified in a. **c**, Bar plot showing relative percentage of different CD45+ cell types per gut layer. Dashed lines represent the expected percentage of different CD45+ cell types per layer. **d**, UMAPs with heatmap colour coding to show expression for canonical markers for each CD45+ cell type identified in b.

**Extended Data Figure 2: a**, Bar plot showing relative percentage of gut layer per different Mono and Mac subpopulations. Dashed lines represent the expected percentage of different Mono and Mac subpopulations per layer for Fig. 1b. **b**, Bar plot showing relative percentage of different Mono and Mac subpopulations per gut layer from Fig. 1b

**Supplementary Figure 3**. Gating strategy for CD45+ cell sorting for muscularis externa and submucosa; and the gating strategy for the mucosal layer sorting 50% CD45+ cell and 50% monocyte/macrophage

