## Supplementary figures and images for "Characterization of Gut Macrophages in the Human Gut"

### Supplementary Figure 1

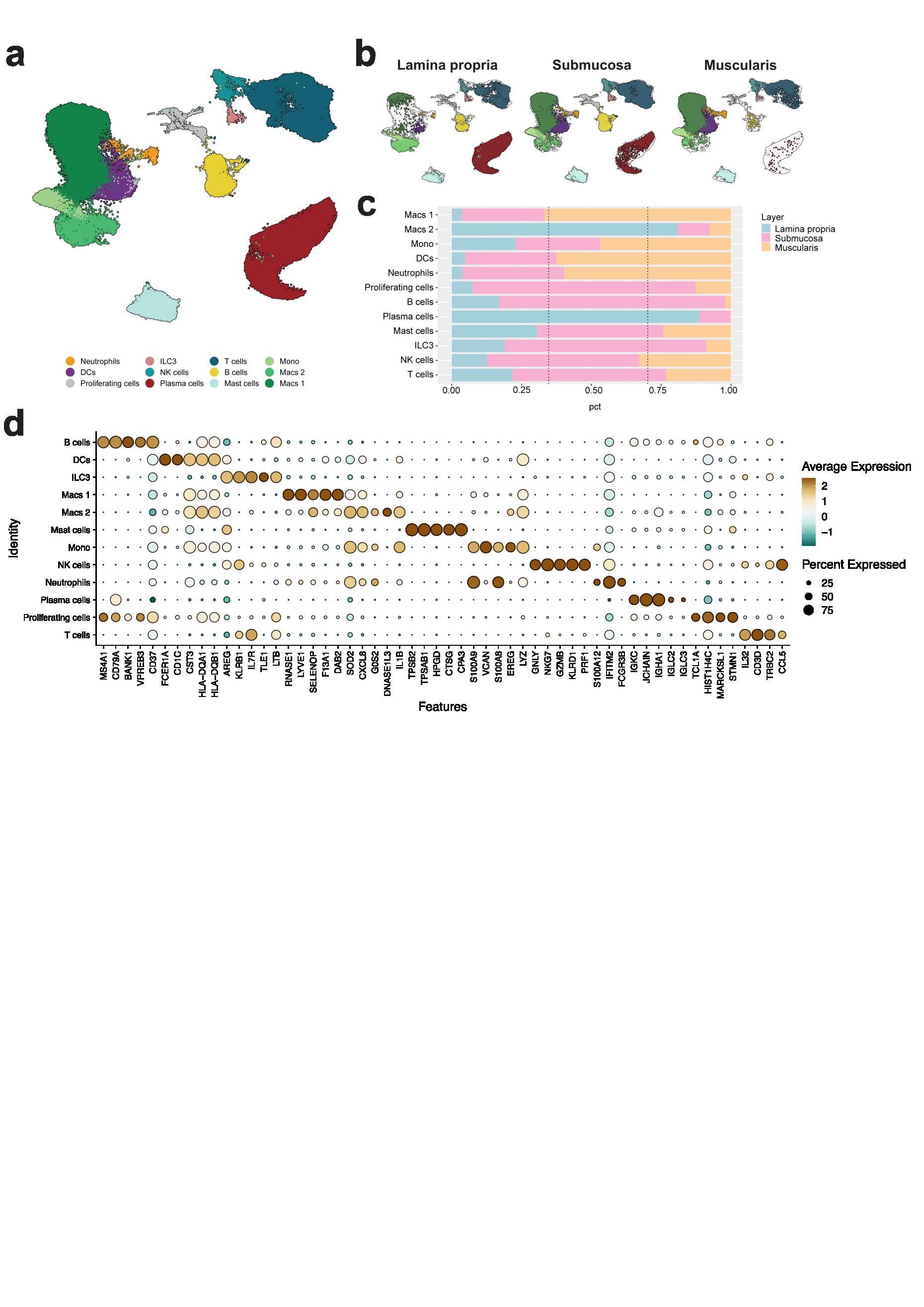

### Supplementary Figure 2

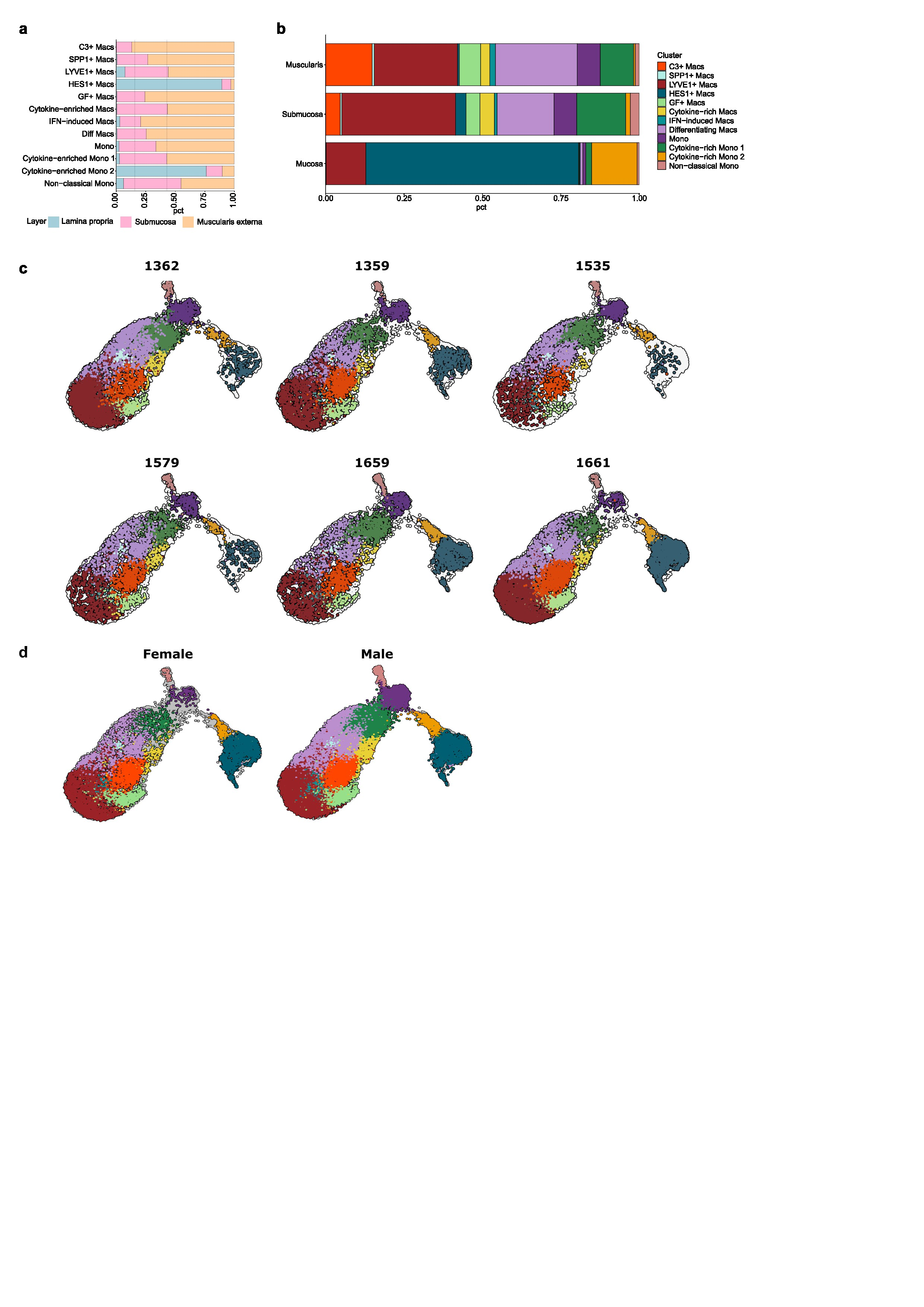

### Supplementary Figure 3

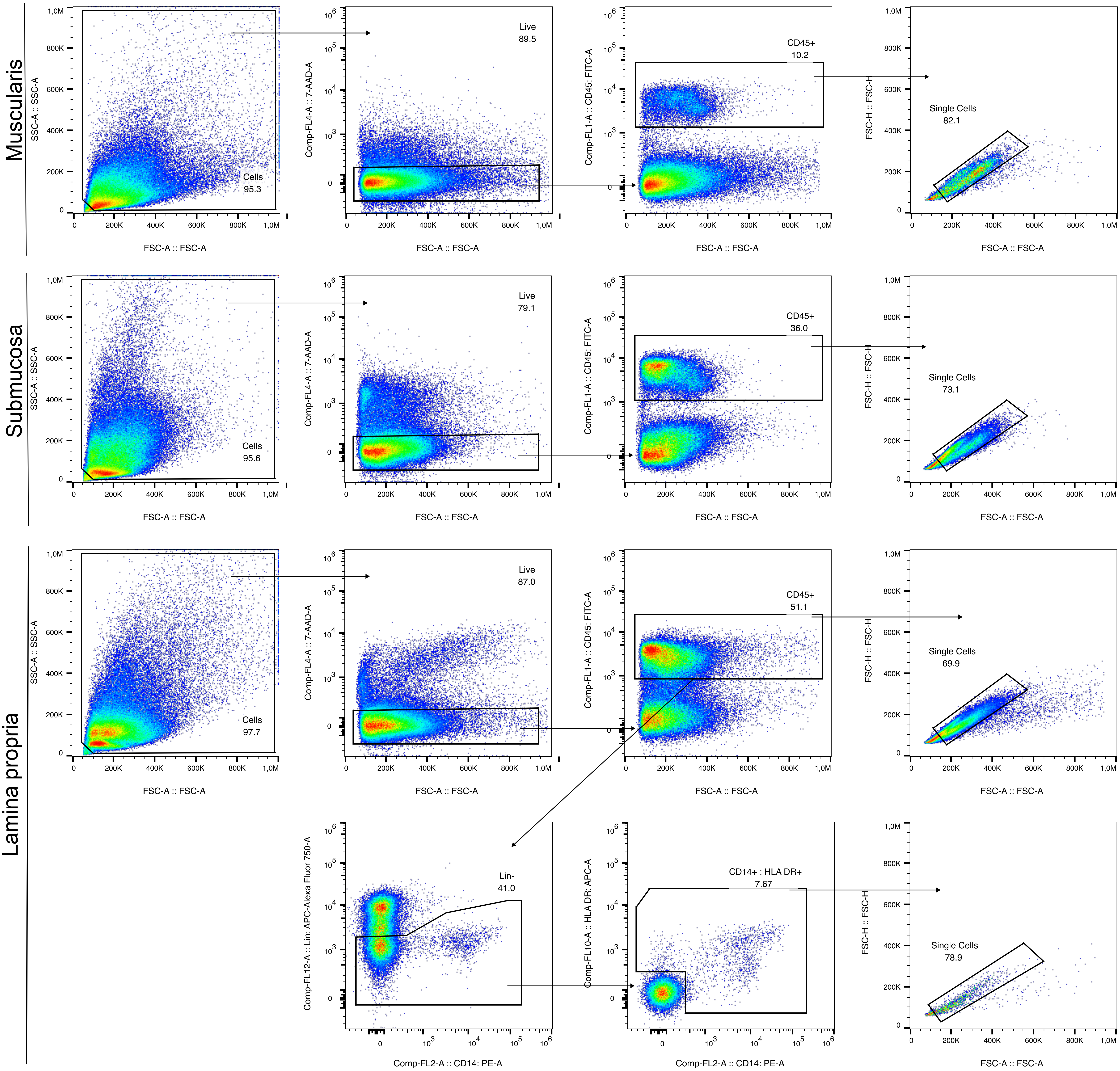

Muscularis
SSC-A :: SSC-A
1,0M
800K
600K
400K
200K
0
Cells
95.3
0 200K 400K 600K 800K 1,0M
FSC-A :: FSC-A
Comp-FL4-A :: 7-AAD-A
$10^6$
$10^5$
$10^4$
$10^3$
0
Live
89.5
0 200K 400K 600K 800K 1,0M
FSC-A :: FSC-A
Comp-FL1-A :: CD45: FITC-A
$10^6$
$10^5$
$10^4$
$10^3$
0
CD45+
10.2
0 200K 400K 600K 800K 1,0M
FSC-A :: FSC-A
FSC-H :: FSC-H
1,0M
800K
600K
400K
200K
0
Single Cells
82.1
0 200K 400K 600K 800K 1,0M
FSC-A :: FSC-A
Submucosa
SSC-A :: SSC-A
1,0M
800K
600K
400K
200K
0
Cells
95.6
0 200K 400K 600K 800K 1,0M
FSC-A :: FSC-A
Comp-FL4-A :: 7-AAD-A
$10^6$
$10^5$
$10^4$
$10^3$
0
Live
79.1
0 200K 400K 600K 800K 1,0M
FSC-A :: FSC-A
Comp-FL1-A :: CD45: FITC-A
$10^6$
$10^5$
$10^4$
$10^3$
0
CD45+
36.0
0 200K 400K 600K 800K 1,0M
FSC-A :: FSC-A
FSC-H :: FSC-H
1,0M
800K
600K
400K
200K
0
Single Cells
73.1
0 200K 400K 600K 800K 1,0M
FSC-A :: FSC-A
Lamina propria
SSC-A :: SSC-A
1,0M
800K
600K
400K
200K
0
Cells
97.7
0 200K 400K 600K 800K 1,0M
FSC-A :: FSC-A
Comp-FL4-A :: 7-AAD-A
$10^6$
$10^5$
$10^4$
$10^3$
0
Live
87.0
0 200K 400K 600K 800K 1,0M
FSC-A :: FSC-A
Comp-FL1-A :: CD45: FITC-A
$10^6$
$10^5$
$10^4$
$10^3$
0
CD45+
51.1
0 200K 400K 600K 800K 1,0M
FSC-A :: FSC-A
FSC-H :: FSC-H
1,0M
800K
600K
400K
200K
0
Single Cells
69.9
0 200K 400K 600K 800K 1,0M
FSC-A :: FSC-A
Comp-FL12-A :: Lin: APC-Alexa Fluor 750-A
$10^6$
$10^5$
$10^4$
$10^3$
0
Lin-
41.0
0 $10^3$ $10^4$ $10^5$ $10^6$
Comp-FL2-A :: CD14: PE-A
Comp-FL10-A :: HLA DR: APC-A
$10^6$
$10^5$
$10^4$
$10^3$
0
CD14+ : HLA DR+
7.67
0 $10^3$ $10^4$ $10^5$ $10^6$
Comp-FL2-A :: CD14: PE-A
FSC-H :: FSC-H
1,0M
800K
600K
400K
200K
0
Single Cells
78.9
0 200K 400K 600K 800K 1,0M
FSC-A :: FSC-A
